# Distinct Developmental Activities of *Mmp13* Cis-Regulatory Elements Reveal a Compact Bone-Associated Enhancer and a Broadly Active Distal Regulatory Region

**DOI:** 10.64898/2026.12.10.772914

**Authors:** Sara Ibrahim AlSalhi, Mohammad Alhashmi, Ke Liu, George Bou-Gharios

**Affiliations:** Institute of Life Course and Medical Sciences, department of musculoskeletal and Ageing Science, University of Liverpool. UK; Department of Medical Laboratory Sciences, Faculty of Applied Medical Sciences, King Abdulaziz University, Jeddah, Saudi Arabia; Neuroscience and Geoscience Unit, King Fahd Medical Research Centre, King Abdulaziz University, Jeddah, Saudi Arabia

**Keywords:** *Mmp13*, cis-regulatory elements, enhancer, RUNX2, skeletal development, osteoblast, chondrocyte, extracellular matrix, endochondral ossification

## Abstract

Matrix metalloproteinase 13 (MMP13) contributes to extracellular matrix remodelling during skeletal development, particularly during chondrocyte maturation and endochondral ossification. Although distal regulatory elements associated with *Mmp13* transcription have been characterised in cultured osteoblastic cells, their spatial activities during embryonic development remain largely unexplored. Here, we investigated the developmental regulatory landscape of the mouse *Mmp13* locus by integrating evolutionary conservation, ENCODE histone modification profiles from E14.5 mouse limb tissue, and previously published RUNX2 occupancy data. The proximal promoter and distal regulatory regions located approximately 10, 19, 20 and 30 kb upstream of the transcription start site were examined using reporter assays in MC3T3-E1, NIH3T3 and SW1353 cells and HSP68–LacZ reporter constructs in E15.5 transient transgenic mouse embryos. The tested sequences exhibited distinct activities across cultured cell types and developing tissues. Progressive reduction of the −20 kb regulatory region from S to M and W preserved a predominantly bone-associated reporter expression pattern. Notably, the 383 bp W fragment retained characteristic skeletal reporter expression in all four independent transgenic embryos examined. In contrast, the newly characterised 307 bp −19 kb region D, associated with H3K4me1, H3K4me3 and H3K27ac signals in embryonic limb tissue and RUNX2 occupancy in osteoblastic cells, directed broader skeletal and non-skeletal reporter expression despite relatively low activity in vitro. The truncated −30 kb fragment, retaining only the more distal of two putative RUNX2-binding sites, exhibited substantial activity in cultured cells but limited skeletal reporter activity at E15.5. Together, these findings reveal distinct developmental regulatory properties among distal *Mmp13* sequences, identify a compact bone-associated enhancer and highlight the importance of sequence composition and developmental context in determining spatial regulatory activity.

## 1. Introduction

Matrix metalloproteinase 13 (MMP13), also known as collagenase-3, is a zinc-dependent extracellular matrix-degrading enzyme involved in the remodelling of collagen-rich tissues. MMP13 contributes to physiological tissue development and remodelling and has also been implicated in pathological processes, including osteoarthritis and other disorders associated with extracellular matrix degradation (Vincenti and Brinckerhoff, 2002). During endochondral ossification, cartilage undergoes a coordinated series of developmental changes involving chondrocyte proliferation, hypertrophic differentiation, matrix remodelling, vascular invasion, and replacement of cartilage by bone. MMP13 contributes to these events through its ability to degrade cartilage extracellular matrix components. Genetic studies in mice have demonstrated that loss of *Mmp13* disrupts normal growth plate organization and endochondral bone development, highlighting its importance in skeletal maturation (Inada et al., 2004; Stickens et al., 2004).

The spatial and temporal expression of *Mmp13* is therefore likely to require precise transcriptional regulation. Gene expression is controlled by interactions between promoter sequences, distal cis-regulatory elements, and transcription factors. Enhancers can direct tissue- and developmental stage-dependent transcriptional activity, and individual genes may be associated with multiple regulatory sequences contributing different aspects of their expression patterns (Maston et al., 2006). Previous investigations of *Mmp13* transcription have identified regulatory mechanisms involving the proximal promoter and transcription factors such as AP-1 and RUNX2 (Vincenti and Brinckerhoff, 2002; Mengshol et al., 2001). RUNX2 is particularly relevant to skeletal development because of its role in osteoblast differentiation and chondrocyte maturation (Komori, 2010).

*Mmp13* Proximal promoter activity is regulated through intracellular signalling pathways involving p38 MAPK and JNK, with RUNX2 contributing to this transcriptional response (Mengshol et al., 2001; Meyer et al., 2015, 2016). These findings illustrate how extracellular signals can influence *Mmp13* transcription through interactions between signalling pathways and promoter-associated transcription factors. Genome-wide studies in osteoblastic cells have further identified RUNX2-associated regulatory regions distributed across the *Mmp13* locus (Meyer et al., 2014). Subsequent functional investigations demonstrated that distal sequences located approximately 10, 20, and 30 kb upstream of Mmp13 participate in transcriptional regulation in cultured osteoblasts, including responses to hormonal and differentiation-associated signals (Meyer et al., 2015, 2016).

However, regulatory activity in cultured cells does not necessarily predict the spatial activity of a sequence during embryonic development. The contribution of individual distal *Mmp13* sequences to tissue-associated reporter expression in developing skeletal structures remains incompletely characterized. To identify candidate regions for functional investigation, epigenomic profiling offers an approach for identifying candidate regulatory regions. Histone modifications such as H3K4me1 and H3K27ac are commonly associated with enhancer activity, whereas H3K4me3 is frequently enriched at promoters (Guenther et al., 2007). Combining these signatures with evolutionary conservation and transcription-factor occupancy data can guide the selection of candidate cis-regulatory sequences for experimental assessment (Heintzman et al., 2007; Creyghton et al., 2010).

In the present study, we investigated the regulatory activities of five regions associated with the mouse *Mmp13* locus: the proximal promoter and distal sequences located approximately 10, 19, 20, and 30 kb upstream of the transcription start site. Their activities were examined in cultured osteoblastic, fibroblastic, and chondrogenic cell models and in E15.5 transient transgenic mouse embryos. Particular attention was directed toward progressive fine mapping of the −20 kb region and characterization of the newly examined −19 kb region D. We demonstrate that progressively smaller fragments of the −20 kb region retain predominantly bone-associated reporter activity, whereas region D directs a broader developmental expression pattern. These findings provide new insight into the functional diversity of distal cis-regulatory sequences associated with *Mmp13*during embryonic skeletal development.

## 2. Materials and Methods

### 2.1. Identification of candidate Mmp13 cis-regulatory regions

Candidate cis-regulatory sequences associated with the mouse *Mmp13* locus were identified through analysis of publicly available genomic datasets using the UCSC Genome Browser and ENCODE resources. Histone modification profiles from E14.5 mouse limb tissue were examined, including H3K4me1, H3K4me3, and H3K27ac. These datasets were used to identify regions exhibiting chromatin signatures potentially associated with transcriptional regulation. Evolutionary conservation was evaluated using multispecies sequence alignments. Publicly available transcription-factor occupancy datasets were also examined, including previously published RUNX2 ChIP-seq data obtained from differentiated osteoblastic cells (Meyer et al., 2014).

Candidate sequences were selected based on the combined evidence from histone modification profiles, evolutionary conservation, and transcription-factor occupancy. Sequences under peak activity were selected as minimal sequences to be tested in vitro and vivo including the proximal *Mmp13* promoter (−209 to +10 bp relative to the transcription start site TSS), region C (−10.99 to −10.02 kb), region D (−19.24 to −18.94 kb), sequences within the approximately −20 to −22 kb region, and region E (−29.77 to −29.37 kb). The approximately −20 kb region was further subdivided into smaller fragments to investigate whether progressively shorter sequences retained the developmental reporter activity observed with the larger region. The genomic coordinates and lengths of the selected sequences are provided in the Supplementary figure 1 and 2. Sequence alignment analysis was performed to compare the selected proximal promoter and distal regulatory regions with previously reported Mmp13 sequences (Mengshol et al., 2001; Meyer et al., 2015), as shown in Supplementary Figure 3.

### 2.2. Amplification and cloning of regulatory sequences

Candidate *Mmp13* regulatory sequences were amplified by polymerase chain reaction using sequence-specific oligonucleotide primers. PCR amplification was performed using a Bio-Rad T100 or Thermo Fisher SimpliAmp thermal cycler. The amplified fragments were prepared for insertion into an HSP68 minimal promoter–*LacZ* reporter vector. Restriction enzyme digestion and ligation were performed using appropriate enzymes, including XhoI, HindIII, and T4 DNA ligase, as required for individual constructs. Recombinant plasmids were screened and verified before use in reporter experiments. The reporter constructs contained the selected regulatory sequence upstream of the HSP68 minimal promoter and the bacterial *LacZ* reporter gene.

### 2.3. Cell culture and transfection

Cells were transfected with the indicated reporter constructs using Lipofectamine 3000 according to the experimental protocol. Reporter activity was assessed approximately 48 hours after transfection. Reporter activities were examined in three cultured cell models: mouse MC3T3-E1 preosteoblastic cells, mouse NIH3T3 fibroblasts, and human SW1353 chondrosarcoma cells. Cells were maintained in appropriate culture media supplemented with fetal bovine serum and antibiotics at 37°C in a humidified atmosphere containing 5% CO₂.

### 2.4. In vitro β-galactosidase reporter assay

Following transfection, cells were lysed and β-galactosidase reporter activity was measured using the Galacto-Light Plus chemiluminescent detection system. Luminescence was quantified using a luminometer. Reporter activities were compared among constructs within each cell line, with the proximal *Mmp13* promoter serving as a reference for the comparisons described in the Results. Each plasmid was assessed using six technical replicates, as described in the original experimental protocol.

### 2.5. Generation of transient transgenic mouse embryos

DNA constructs were prepared for pronuclear microinjection to generate transient transgenic mouse embryos. Following embryo manipulation and transfer into pseudopregnant recipient females, embryos were collected at embryonic day 15.5 (E15.5). All animal procedures were performed in accordance with the Animals (Scientific Procedures) Act 1986 (ASPA) and the relevant UK Home Office regulations, under Project Licence No. 70/9047, held by Professor George Bou-Gharios, at the University of Liverpool.

### 2.6. Genotyping of transgenic embryos

Genomic DNA was isolated from embryonic or associated tissues using proteinase K-based extraction procedures. The presence of the reporter transgene was assessed by PCR using *LacZ*-specific primers:

LacZF: 5′-GTTGCAGTGCACGGCAGATACACTTGCTGA-3′

LacZR: 5′-GCCACTGGTGTGGGCCATAATTCAATTCGC-3′

The expected amplification product was approximately 389 bp.

### 2.7. Whole-mount X-gal staining and histological analysis

E15.5 embryos were washed in phosphate-buffered saline and fixed using a glutaraldehyde- and formalin-containing fixative. Embryos were subsequently incubated in X-gal staining solution containing potassium ferricyanide and potassium ferrocyanide to visualize β-galactosidase activity. Whole-mount staining patterns were documented using an Olympus SZX12 stereomicroscope. For histological examination, stained embryos were dehydrated, cleared, and embedded in paraffin. Sections approximately 5 μm thick were prepared using a microtome and counterstained with eosin. Reporter activity was evaluated qualitatively by examining the anatomical distribution of X-gal staining in skeletal and non-skeletal tissues.

### 2.8. Statistical analysis

In vitro reporter data were analysed using GraphPad software. For comparisons between each regulatory construct and the proximal *Mmp13* promoter within each cell line, Welch’s unpaired t-tests were performed, followed by Holm correction for multiple comparisons. Statistical significance was determined using adjusted P values, with the significance threshold set at P <

0.05. Data are presented as mean ± standard deviation (SD).

## 3. Results

### 3.1. Identification of candidate regulatory regions at the Mmp13 locus

To investigate the transcriptional regulatory landscape of *Mmp13* during skeletal development, we examined genomic sequences upstream of the transcription start site using evolutionary conservation and publicly available epigenomic datasets. Analysis of ENCODE histone modification profiles from E14.5 mouse limb tissue identified several upstream regions exhibiting chromatin signatures associated with transcriptional regulation. These included H3K4me1 and H3K27ac signals, histone modifications frequently associated with enhancer activity. H3K4me3 profiles were also examined to identify promoter-associated chromatin signatures (Figure 1).

**Figure 1.**
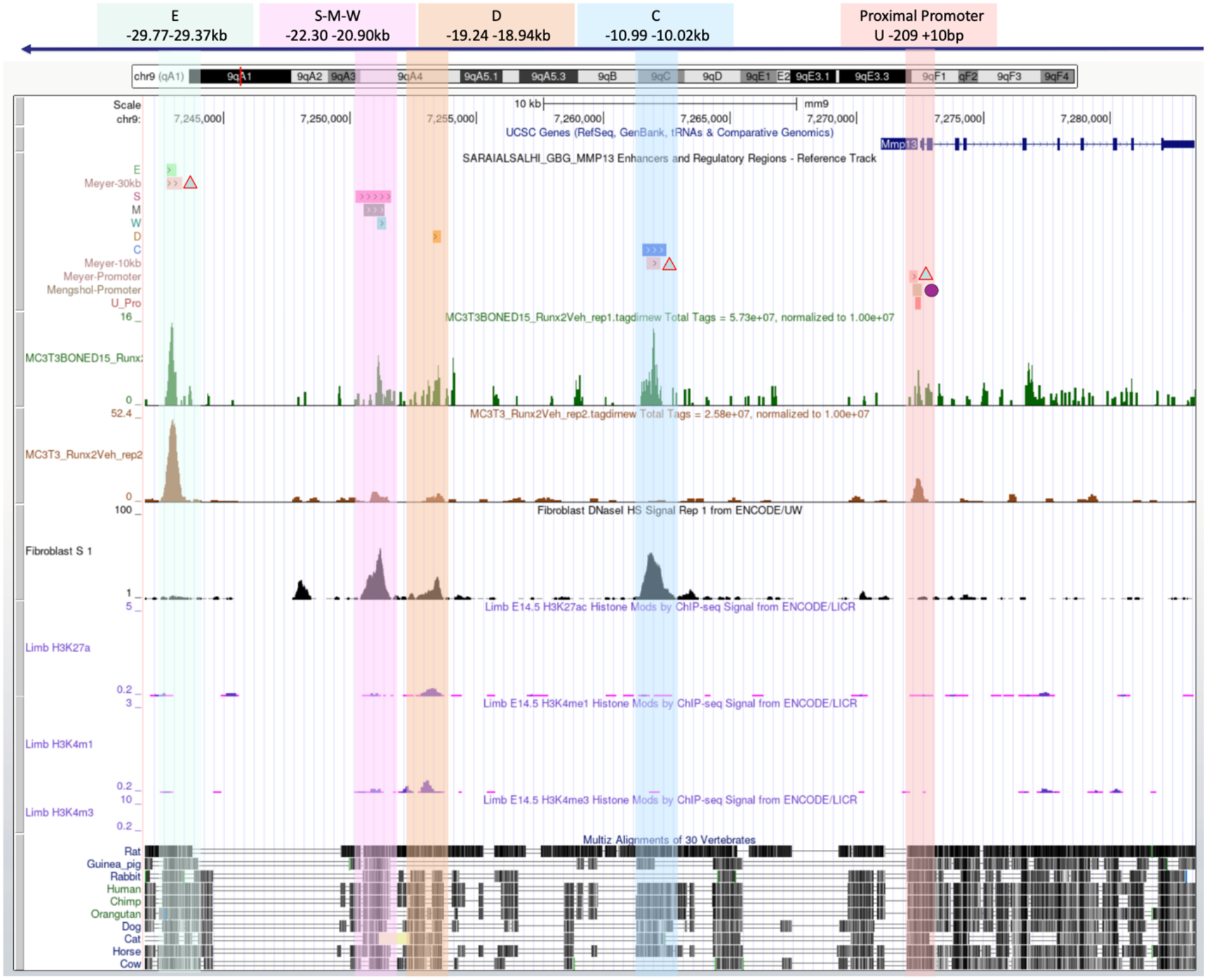
ENCODE-generated genomic mapping showing putative regulatory regions of the mouse *Mmp13* locus based on histone modifications, RUNX2 ChIP-seq, fibroblast-associated signals, and evolutionary conservation. The UCSC Genome Browser (mm9 assembly) shows the proximal promoter region (−209 to +10 bp) and selected candidate regulatory regions: C (−10.99 to −10.02 kb; 974 bp), D (−19.24 to −18.94 kb; 307 bp), S (−22.30 to −20.90 kb; 1,398 bp), M (−21.97 to −21.17 kb; 800 bp), W (−21.46 to −21.08 kb; 383 bp), and E (−29.77 to −29.37 kb; 394 bp). Previously characterized genomic deletion intervals reported by Meyer, Benkusky, and Pike (2015) are indicated (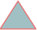). The *Mmp13* proximal promoter region characterized by Mengshol et al. (2001) is also included (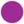).

Evolutionary conservation provided an additional criterion for selecting noncoding sequences potentially subject to functional constraint. The analysis was further informed by previously published RUNX2 occupancy data obtained from differentiated osteoblastic cells (Meyer et al., 2014). The distribution of RUNX2 occupancy across the selected regulatory regions, together with their genomic positions relative to the *Mmp13* locus, is shown in Supplementary Figure 1.

Based on these observations, together with previously reported regulatory sequences, five candidate regions were selected for functional assessment. These included the proximal *Mmp13* promoter (−209 to +10 bp) and distal sequences located at region C (−10.99 to −10.02 kb), region D (−19.24 to −18.94 kb), sequences within the approximately −20 to −22 kb region, and region E (−29.77 to −29.37 kb).

### 3.2. Differential activities of Mmp13 cis-regulatory sequences in cultured cells

The transcriptional activities of the selected regulatory sequences were examined using reporter assays in MC3T3-E1 osteoblastic cells, NIH3T3 fibroblasts, and SW1353 human chondrosarcoma cells. Reporter activity was measured 48 h after transfection and compared with that of the proximal *Mmp13* promoter within each cell line (Figure 2).

**Figure 2.**
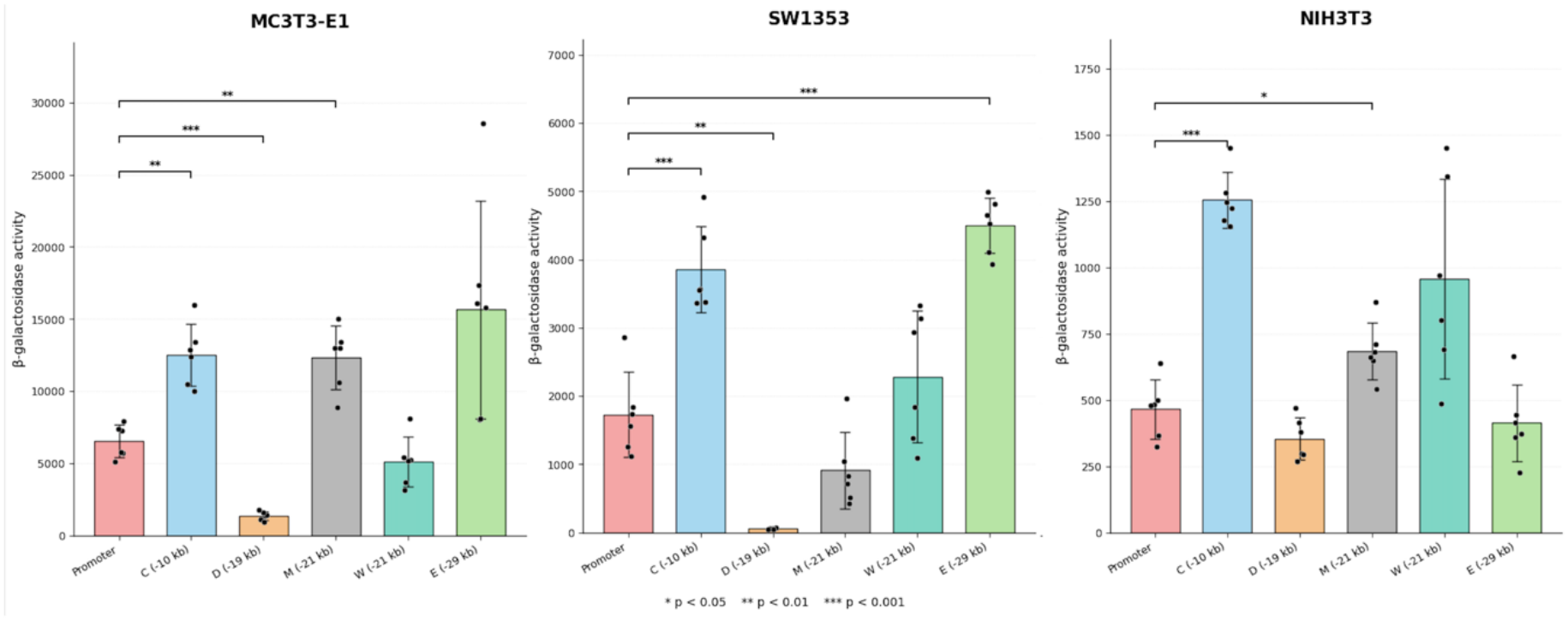
Comparative analysis of *Mmp13* promoter and candidate enhancer transient reporter activity (48 h) in three cell lines. β-Galactosidase reporter activity was measured for the proximal *Mmp13* promoter (−209 to +10 bp) and five candidate regulatory regions: C (−10.99 to −10.02 kb), D (−19.24 to −18.94 kb), M (−21.97 to −21.17 kb), W (−21.46 to −21.08 kb), and E (−29.77 to −29.37 kb) in MC3T3-E1, SW1353, and NIH3T3 cells. Bars represent the mean ± standard deviation (SD), with individual measurements shown as black dots (n = 6). Each candidate region was compared with the proximal promoter within the same cell line using Welch’s unpaired t-test, followed by Holm correction for multiple comparisons. Only statistically significant comparisons are indicated: *\* p* < 0.05, ** p < 0.01, and *\*\*\* p* < 0.001.

In MC3T3-E1 cells, region C (−10.99 to −10.02 kb) and subregion M (−21.97 to −21.17 kb) exhibited significantly higher reporter activities than the proximal promoter. In contrast, region D (−19.24 to −18.94 kb) displayed significantly lower activity than the proximal promoter. While Region E showed an increased mean reporter activity, but this difference did not reach statistical significance after multiple-comparison correction (Figure 2).

In SW1353 cells, regions C and E (−29.77 to −29.37 kb) exhibited significantly higher reporter activities than the proximal promoter, whereas region D showed significantly lower reporter activity (Figure 2).

In NIH3T3 fibroblasts, regions C and M exhibited significantly higher reporter activities than the proximal promoter. Although region W showed an increased mean activity, this difference did not reach statistical significance. Regions D and E also did not differ significantly from the promoter reference (Figure 2).

Together, these findings demonstrate that the tested *Mmp13* regulatory sequences exhibit distinct reporter activities across the three cultured cell types. Region C and M showed significantly increased activity in all three cell lines, whereas the activity of the other regions varied according to the cellular context. Notably, region D exhibited significantly lower activity in MC3T3-E1 and SW1353 cells.

### 3.3. Progressive reduction of the −20 kb regulatory region preserves predominantly bone-associated reporter expression

To examine the spatial regulatory activities of the selected sequences during skeletal development, candidate regions were cloned into LacZ reporter constructs and analysed in transient transgenic mouse embryos at E15.5. Genomic regions encompassing the *Mmp13* TSS, proximal promoter, previously reported deletion regions, and selected candidate regulatory sequences were identified using the mouse reference genome assembly mm9 (NCBI37). The TSS was defined as chr9:7,272,514, corresponding to RefSeq transcript NM_008607.Genomic coordinates and lengths for the transcript, promoter regions, deletion regions reported by Meyer et al. (2015), and the proximal promoter region described by Mengshol et al. (2001) were used to determine the locations and lengths of the selected regions. Sequence alignment confirmed 100% identity across the 220-bp U promoter fragment and the corresponding sequence within the 370-bp proximal promoter region reported by Mengshol et al. (2001). Comparison with the promoter deletion interval reported by Meyer et al. (2015) identified a 111-bp region of 100% sequence identity with the U promoter fragment (Supplementary Figure 1 and 3).

**Figure 3.**
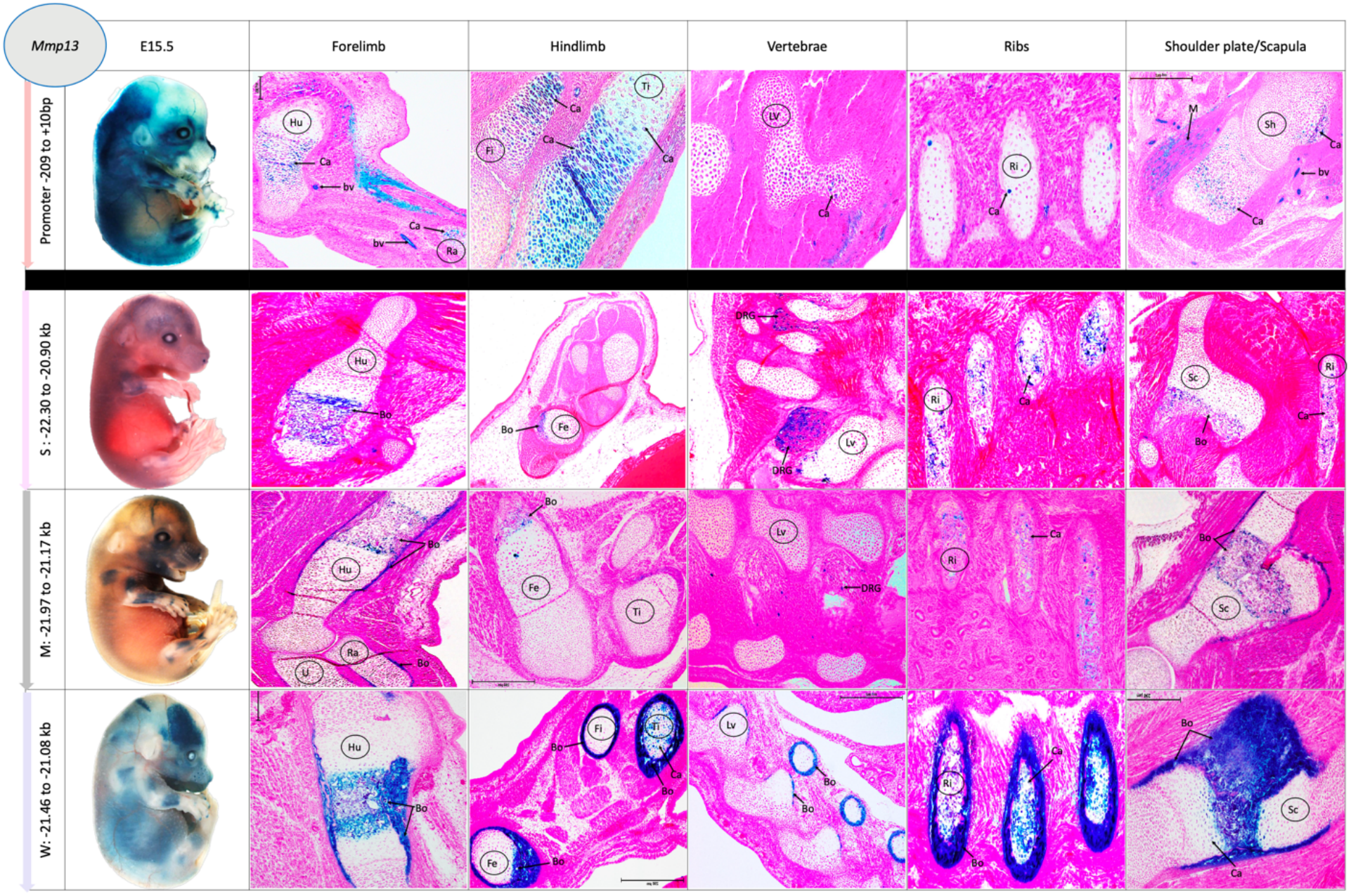
β-Galactosidase transgene activity in putative regulatory regions showing the spatial distribution of reporter expression in embryonic day 15.5 (E15.5). Representative skeletal structures include the forelimbs, hindlimbs, vertebrae, ribs, and shoulder plate (scapula). The regulatory regions analysed comprise the *Mmp13* proximal promoter (−209 to +10 bp) and the major distal enhancer region S (−22.30 to −20.90 kb), which is further subdivided into two regions: M (−21.97 to −21.17 kb) and W (−21.46 to −21.08 kb). Abbreviations: Hu, humerus; U, ulna; Ra, radius; Lv, lumbar vertebrae; Fe, femur; Fi, fibula; Ti, tibia; Ri, ribs; Sc, scapula; Sh, shoulder plate; bv, blood vessels; DRG, dorsal root ganglion; Ca, cartilage; Bo, bone.

Whole-mount X-gal staining Our proximal *Mmp13* promoter, extending from approximately (−209 to +10 bp) relative to the transcription start site revealed detectable reporter activity in the dorsal region, extending toward the developing limbs. Histological examination identified sporadic reporter expression in proliferating and hypertrophic chondrocytes, as well as in some osteoblasts. Additional staining was observed in small blood vessels, tendons, ligaments, and skeletal muscle (Figure 3). We next examined the larger distal regulatory region designated S, located approximately 20–22 kb upstream of the *Mmp13*transcription start site. In E15.5 transgenic embryos, region S directed prominent reporter expression in developing skeletal structures.

Histological examination revealed staining predominantly associated with developing bone and regions undergoing ossification. Reporter activity was observed in skeletal structures including the ulna, radius, fibula, tibia, lumbar vertebrae, costal cartilage, shoulder blade, and digits of the forelimb. Compared with the proximal promoter, region S directed a more predominantly bone-associated expression pattern (Figure 3). To identify smaller sequences capable of retaining this developmental activity, region S was progressively subdivided. The resulting fragment M (−21.97 to −21.17 kb) retained reporter expression predominantly in developing bone, including osteoblast-associated regions and chondrocyte populations. Although reporter staining was not uniformly distributed across all cells within the affected structures, the overall spatial distribution remained concentrated in skeletal tissues (Figure 3).

Further sequence reduction, informed by the RunX2 occupancy profile, generated a fragment designated W, extending approximately from −21.46 to −21.08 kb upstream of the *Mmp13* transcription start site. Despite its compact size of 383 bp, W retained the characteristic bone-associated reporter expression pattern observed with the larger S and M fragments. Reporter activity was evident in developing skeletal structures, including the limbs and ribs, particularly in regions corresponding to primary ossification centres (Figure 3). The characteristic skeletal reporter pattern was observed in all four independent W transgenic embryos examined. Together, these observations demonstrate that the predominantly bone-associated reporter activity of the larger −20 kb regulatory region is preserved following progressive sequence reduction. W represents the smallest tested sequence retaining this characteristic developmental expression pattern.

### 3.4. The −10 kb regulatory region directs reporter expression in skeletal and non-skeletal tissues

Region C (−10.99 to −10.02 kb), Sequence comparison showed that the 567-bp of the−10-kb deletion interval reported by Meyer et al. (2015) was within the 974-bp C region (Supplementary Figure 1 and 3). Region C exhibited significantly increased reporter activity in MC3T3-E1 osteoblastic cells, NIH3T3 fibroblasts, and SW1353 cells compared with the proximal promoter, was subsequently examined in E15.5 transgenic mouse embryos. Whole-mount X-gal staining revealed reporter expression concentrated in the rostral region, with additional staining extending into the developing forelimbs and hindlimbs (Figure 4). Histological examination demonstrated sporadic reporter expression in chondrocytes of the long bones, shoulder blade, ribs, and vertebrae. Additional activity was detected in non-skeletal tissues, including tendons and dermis (Figure 4). Thus, region C directed reporter expression in both skeletal and non-skeletal tissues during embryonic development, indicating a broader spatial distribution than that observed with the W fragment.

**Figure 4.**
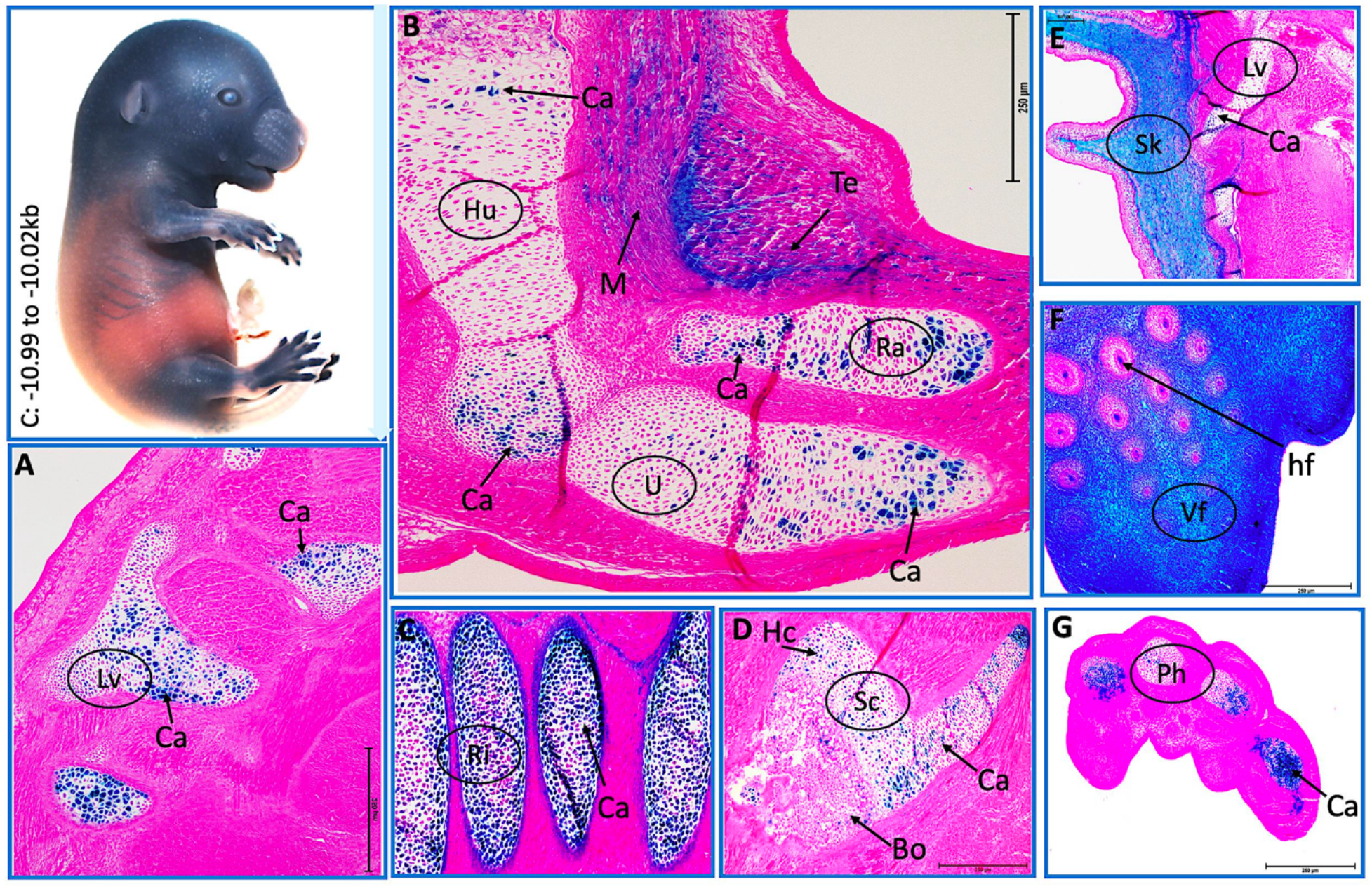
β-Galactosidase transgene activity in putative region C (−10.99 to −10.02 kb), showing the spatial pattern of reporter expression in embryonic day 15.5 (E15.5). The whole-mount embryo (top left) illustrates the overall distribution of reporter activity, while histological sections (A–G) show its localization in different anatomical structures. (A) Lumbar vertebrae. (B) Forelimb skeletal elements, including the humerus, ulna, and radius. (C) Ribs. (D) Scapular region. (E) Skin and lumbar vertebral regions. (F) Vibrissae and hair follicles. (G) Forelimb digits. Abbreviations: Lv, lumbar vertebrae; Hu, humerus; U, ulna; Ra, radius; Ri, ribs; Sc, scapula; Sk, skin; Ca, cartilage; Bo, bone; M, muscle; Te, tendon; hf, hair follicle; Vf, vibrissae follicle; Ph, phalanges.

### 3.5. The −30 kb regulatory region exhibits limited skeletal reporter activity at E15.5

We next examined the activity of region E (−29.77 to −29.37 kb), located approximately 30 kb upstream of the *Mmp13* transcription start site. This region was of particular interest because previous studies identified prominent RUNX2 occupancy and demonstrated an important contribution of the −30 kb regulatory region to basal *Mmp13* transcription in cultured osteoblastic cells (Meyer et al., 2015). Comparison of the sequence used in the present study with the regulatory region described by Meyer et al. (2015) revealed that our construct was approximately 225 bp shorter. Consequently, the tested sequence retained the distal RUNX2-binding site but lacked the more proximal RUNX2-binding site within the previously characterized −30 kb regulatory region.

Despite this difference in sequence composition, region E exhibited substantial reporter activity in cultured cells, particularly in MC3T3-E1 and SW1353 cells (Figure 2). However, analysis of E15.5 transgenic mouse embryos revealed limited detectable reporter activity in developing skeletal tissues (Figure 5). In particular, the truncated −30 kb sequence did not reproduce the predominantly bone-associated reporter expression pattern observed with the −20 kb region and its smaller derivatives, S, M, and W. These findings demonstrate that the tested −30 kb fragment, containing only one of the two RUNX2-binding sites, retains transcriptional activity in cultured cells but is insufficient to direct prominent skeletal reporter expression at E15.5 under the experimental conditions examined.

**Figure 5.**
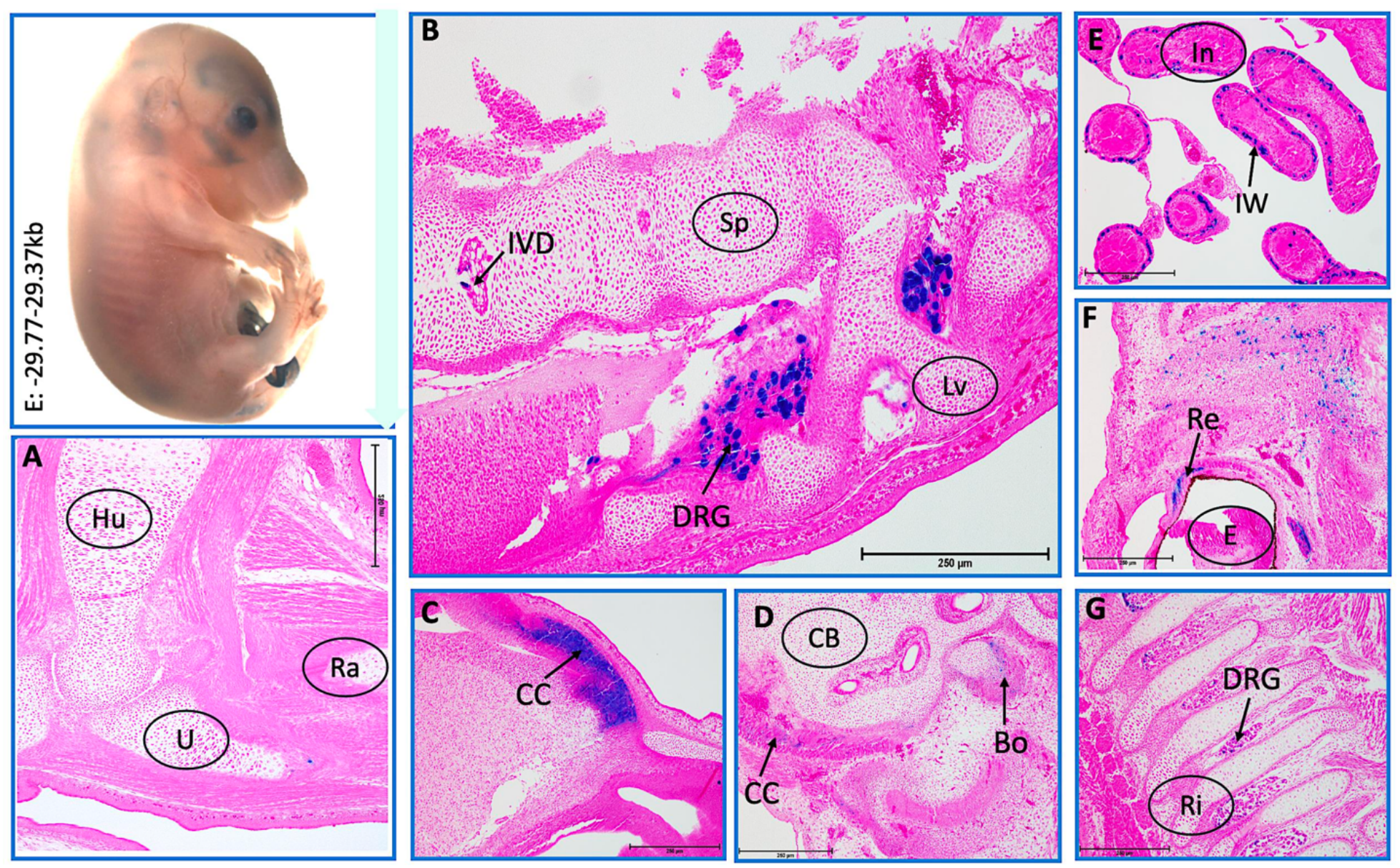
β-Galactosidase transgene activity in regulatory region E (−29.77 to −29.37 kb), showing the spatial pattern in embryonic day 15.5 (E15.5). The whole-mount embryo (top left) illustrates the overall distribution of reporter activity, while histological sections (A–G) reveal its localization predominantly in non-skeletal, neural, and visceral structures. Notably, no detectable reporter activity was observed in skeletal tissues, including the humerus and radius. (A) Forelimb skeletal elements, including the humerus and radius, showing an absence of reporter activity. (B) Lumbar vertebral region. (C) Cerebral cortex. (D) Brain region showing reporter activity in the cerebral cortex and additional bone structures. (E) Intestinal region. (F) Eye region, showing reporter activity in the retina. (G) Rib region and associated dorsal root ganglia. Abbreviations: Hu, humerus; Ra, radius; Sp, spinal cord; Lv, lumbar vertebrae; IVD, intervertebral disc; DRG, dorsal root ganglion; CC, cerebral cortex; CB, cerebellum; Bo, bone; In, intestine; IW, intestinal wall; Re, retina; E, eye; Ri, ribs.

### 3.6. The −19 kb regulatory region directs broad reporter expression in skeletal and non-skeletal tissues

We additionally investigated a candidate regulatory region designated D, located approximately −19.24 to −18.94 kb upstream of the *Mmp13* transcription start site. This approximately 307 bp sequence was selected based on evolutionary conservation and genomic regulatory signatures. Analysis of publicly available ENCODE datasets from E15.5 mouse limb tissue revealed H3K4me1, H3K4me3 and H3K27ac signals associated with this region. In addition, previously published RunX2 ChIP-seq data obtained from osteoblastic cells identified a RunX2 occupancy signal overlapping region D (Figure 6).Despite its relatively low reporter activity in cultured cells, region D directed detectable *LacZ* expression in E15.5 transgenic mouse embryos. Whole-mount analysis revealed reporter activity in several developing skeletal structures, including the shoulder blade and craniofacial bones, such as the mandible and occipital region (Figure 6).

**Figure 6.**
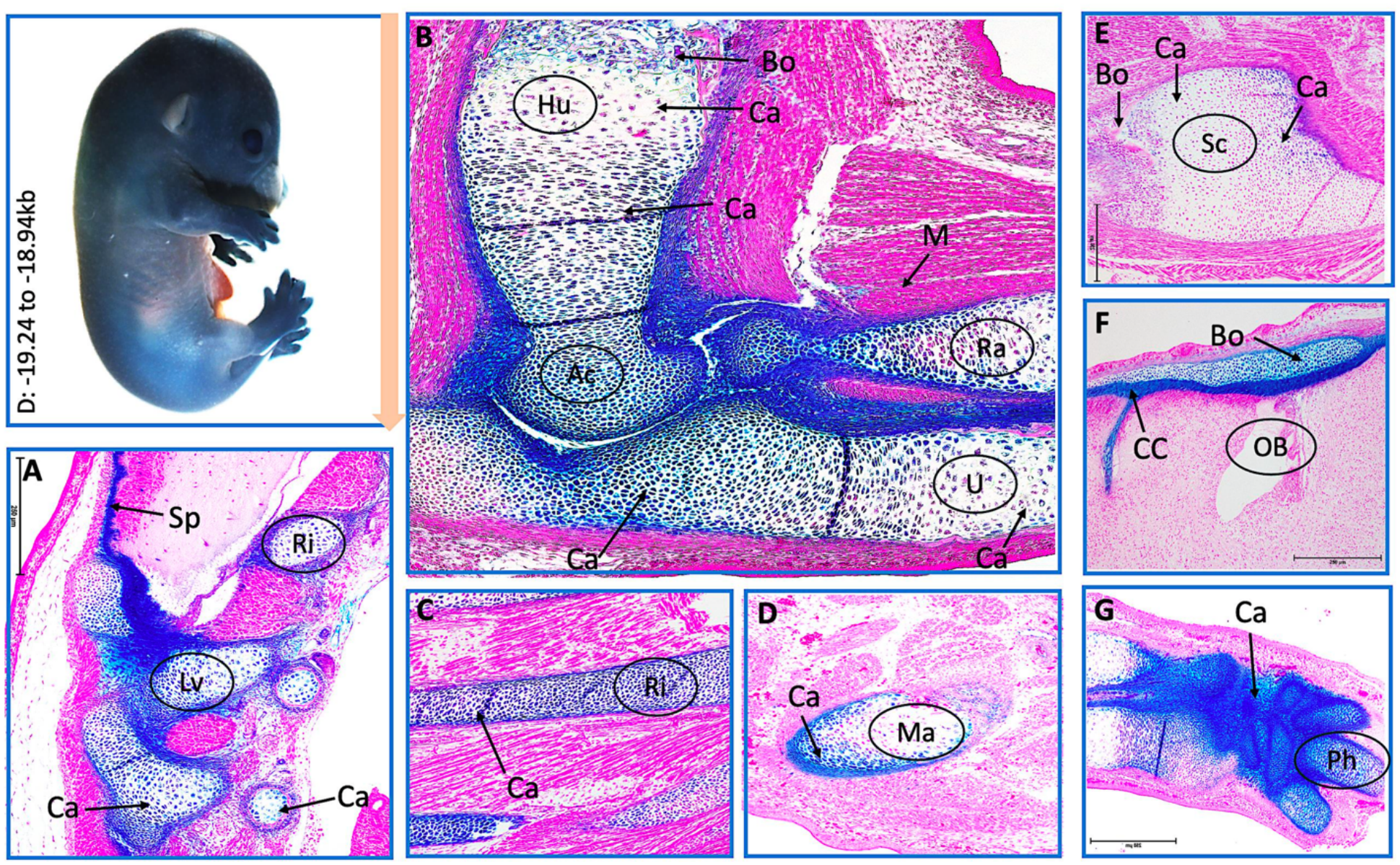
β-Galactosidase transgene activity in putative region D (−19.24 to −18.94 kb), showing the spatial pattern in the embryonic day 15.5 (E15.5). The whole-mount embryo (top left) illustrates the overall distribution of reporter activity, while histological sections (A–G) demonstrate its localization in various skeletal, muscular, and neural structures. (A) Spinal cord, ribs, and lumbar vertebrae. (B) Forelimb skeletal elements, including the humerus, ulna, and radius. (C) Ribs. (D) Mandibular region. (E) Scapular region. (F) Head region, showing reporter activity in the cerebral cortex and associated structures. (G) Developing distal limb region, showing reporter activity in chondrocytes and phalangeal structures. Abbreviations: Sp, spinal cord; Ri, ribs; Lv, lumbar vertebrae; Hu, humerus; U, ulna; Ra, radius; Ac, acromion; Ma, mandible; Sc, scapula; Ca, cartilage; Bo, bone; M, muscle; CC, cerebral cortex; OB, occipital bones; ph, phalanges.

Histological examination demonstrated reporter expression in chondrocytes and additional non-chondrocytic cell populations. Overall, the expression pattern directed by region D resembled that of the proximal *Mmp13* promoter but extended across a broader range of skeletal and non-skeletal cell populations (Figure 6). The contrasting activities of region D in cultured cells and developing embryos indicate that relatively low in vitro reporter activity does not necessarily predict restricted spatial activity during embryonic development. Furthermore, the broad expression pattern of D differs from the predominantly bone-associated activity of the S, M, and W fragments, demonstrating that distinct distal regulatory sequences at the *Mmp13* locus can direct different patterns of embryonic reporter expression.

## 4. Discussion

The regulation of gene expression during skeletal development requires coordinated interactions between transcription factors and cis-regulatory DNA sequences. These interactions contribute to the establishment of spatially and temporally controlled gene expression patterns that guide the differentiation of skeletal cell populations and the extracellular matrix remodelling events associated with endochondral ossification (Spitz and Furlong, 2012; Friedman et al., 2024). MMP13 is an important mediator of cartilage matrix remodelling, and genetic studies have demonstrated that its absence disrupts growth plate organization and normal skeletal development (Inada et al., 2004; Stickens et al., 2004). Understanding the regulatory sequences associated with its developmental expression is therefore relevant to the molecular control of skeletal maturation. In the present study, we investigated the activities of multiple cis-regulatory sequences associated with the *Mmp13* locus using cultured-cell reporter assays and transient transgenic mouse embryos. Our findings reveal substantial differences in reporter activity among the proximal promoter and distal regions located approximately 10, 19, 20, and 30 kb upstream of the transcription start site. Two principal observations emerge from this analysis.

First, progressive reduction of the −20 kb regulatory region preserved a predominantly bone-associated reporter expression pattern, identifying the compact W fragment as a sequence sufficient to direct characteristic skeletal reporter activity. This finding is consistent with the concept that relatively small cis-regulatory sequences can contribute to specific spatial patterns of developmental gene expression (Li et al., 2018; Frost et al., 2018). Second, the nearby −19 kb region D exhibited a broader developmental expression pattern despite relatively low reporter activity in cultured cells. Interestingly, region D was the only region examined that showed enrichment for both H3K4me1 and H3K27ac peaks in the ENCODE ChIP-seq datasets visualised through the UCSC Genome Browser. H3K4me1 is commonly associated with enhancer regions, whereas H3K27ac is frequently associated with active enhancers (Heintzman et al., 2007; Creyghton et al., 2010).

The presence of both marks at region D therefore suggests that it may possess chromatin features associated with enhancer activity. However, histone modification profiles alone are insufficient to establish enhancer function or predict its precise spatial activity during development. Moreover, reporter activity in cultured cells may not fully reflect regulatory activity in the embryonic context, as enhancer function can depend on developmental stage, cellular context, and the availability of specific transcriptional cofactors (Long et al., 2016; Rickels and Shilatifard, 2018). Thus, the broader expression pattern observed for D in transient transgenic embryos, despite its relatively low reporter activity in cultured cells, highlights the importance of evaluating candidate regulatory sequences in an appropriate developmental context.

### 4.1. Preservation of bone-associated activity following fine mapping of the −20 kb region

A major finding of this study is the preservation of predominantly bone-associated reporter expression following progressive reduction of the −20 kb regulatory region. The larger S fragment and its smaller derivatives, M and W, exhibited similar overall skeletal distributions, with reporter activity concentrated in developing bone and regions associated with ossification. Notably, the 383 bp W fragment retained the characteristic skeletal reporter expression pattern in several independent transgenic embryos examined. This reproducibility supports the conclusion that W contains sufficient cis-regulatory information to direct the observed developmental reporter activity. The preservation of this pattern following sequence reduction suggests that regulatory information associated with bone-enriched expression is retained within a relatively compact portion of the larger −20 kb region. However, the present experiments do not establish that W is necessary for endogenous *Mmp13* expression. Such a conclusion would require deletion or targeted alteration of the corresponding sequence at its native genomic location. Likewise, the observed reporter expression cannot be interpreted as direct evidence that W regulates osteoblast differentiation or endochondral ossification. Rather, the findings identify a regulatory sequence capable of directing expression in cell populations associated with these developmental processes.

### 4.2. Region D exhibits broader developmental activity despite relatively low activity in vitro

An additional finding is the broad developmental reporter activity associated with the −19 kb region D. Although D displayed relatively low reporter activity in MC3T3-E1 cells compared with the proximal promoter and other tested sequences, it directed detectable expression in both skeletal and non-skeletal tissues in E15.5 embryos. In NIH3T3 and SW1353 cells, its activity was not significantly different from that of the proximal promoter in the comparisons described here. Nevertheless, its embryonic reporter expression extended across a broader range of cell populations than that observed with the predominantly bone-associated S, M, and W fragments. This difference illustrates that the relative magnitude of reporter activity measured in cultured cells does not necessarily predict the anatomical distribution of reporter expression during embryonic development. Several factors may contribute to this distinction, including differences in transcription-factor availability, developmental cell state, and the regulatory environment of the reporter construct. These possibilities remain hypotheses because the present experiments did not directly investigate the mechanisms responsible.

### 4.3. RunX2 occupancy and histone modifications do not uniquely predict developmental reporter patterns

The selection of candidate regulatory sequences in this study was informed by publicly available transcription-factor occupancy and epigenomic datasets. RunX2 is an important regulator of skeletal cell differentiation (Komori, 2010), and previous studies have identified RUNX2-associated regions across the *Mmp13* locus in osteoblastic cells (Meyer et al., 2014). Region D overlaps a RunX2 occupancy signal identified in published osteoblast ChIP-seq data (Meyer et al., 2014). It also exhibits H3K4me1, H3K4me3 and H3K27ac signals in E15.5 mouse limb tissue. These features support its designation as a candidate regulatory region, as H3K4me1 and H3K27ac are commonly associated with enhancer regions and active enhancers, respectively (Heintzman et al., 2007; Creyghton et al., 2010).

However, these observations do not establish the mechanism responsible for its activity in embryonic tissues. Importantly, the RunX2 occupancy data were obtained in an osteoblastic cell context rather than in the exact embryonic cell populations examined in the reporter experiments. Consequently, direct RunX2 binding to D during embryogenesis, or a requirement for RunX2 in its reporter activity, cannot be inferred from these observations alone. The presence of H3K4me1, H3K4me3 and H3K27ac at D is also noteworthy. H3K4me3 is commonly associated with promoter chromatin, particularly around transcription start sites (Guenther et al., 2007), whereas H3K27ac is associated with active promoters and enhancers (Creyghton et al., 2010). Their co-occurrence suggests a regulatory chromatin environment but does not establish whether D functions exclusively as an enhancer or possesses promoter-associated properties. The contrasting expression patterns directed by W and D indicate that genomic regulatory signatures alone are insufficient to predict the full spatial distribution of reporter activity.

### 4.4. The −30 kb region highlights the importance of developmental context

Previous investigations identified the −30 kb regulatory region as a major site of RUNX2 occupancy at the *Mmp13* locus. CRISPR-mediated deletion of this region resulted in a substantial reduction in basal endogenous *Mmp13* transcription in cultured osteoblastic cells, demonstrating its importance in this cellular context (Meyer et al., 2015). In the present study, the tested −30 kb fragment exhibited substantial reporter activity in cultured cells, particularly in SW1353 cells. Its mean activity was also increased in MC3T3-E1 cells, although this difference was not statistically significant after multiple-comparison correction. In contrast, the fragment showed limited detectable skeletal reporter activity in E15.5 transgenic embryos.

Sequence comparison with the previously characterized −30 kb region reported by Meyer et al. (2015) showed that the E fragment used in the present study covered a shorter genomic interval. The tested E fragment was 394 bp in length, compared with the 619-bp deletion interval characterized by Meyer et al. (2015), representing a difference of 225 bp (Supplementary Figure 2). Sequence and transcription factor-binding motif analyses further indicated that the tested fragment retained the distal predicted RUNX2-binding site but lacked the more proximal predicted RUNX2-binding site identified within the previously characterized region. The absence of this additional RUNX2-binding site raises the possibility that the spatial regulatory activity of the −30 kb region during embryonic development depends on a broader sequence context. Cooperative interactions between the two RUNX2-binding sites, or contributions from additional regulatory motifs within the omitted sequence, may be important for directing skeletal expression in vivo.

Interestingly, the truncated sequence retained substantial activity in cultured cells, suggesting that the regulatory information sufficient for support reporter activation in vitro may differ from that required to direct a predominantly skeletal expression during embryogenesis. However, because the complete −30 kb sequence was not examined alongside the truncated fragment in transgenic embryos, the contribution of the missing RUNX2-binding site cannot be established directly. Future comparison of the complete −30 kb regulatory region with truncated and RUNX2-site-mutated derivatives would help determine whether both RUNX2-binding sites are required for its developmental reporter activity. These observations further highlight the importance of both sequence composition and developmental context when assessing the functional properties of distal cis-regulatory elements associated with the *Mmp13* locus.

### 4.5. Implications for skeletal development and extracellular matrix remodelling

The identification of a compact regulatory sequence with predominantly bone-associated reporter activity provides a potential starting point for investigating the transcriptional mechanisms associated with *Mmp13* expression during skeletal maturation. Because MMP13 participates in cartilage extracellular matrix remodelling and endochondral ossification, regulatory sequences active in developing skeletal structures may contribute to the spatial control of gene expression during skeletal development (Inada et al., 2004; Stickens et al., 2004). The present results suggest that the upstream Mmp13 regulatory landscape contains multiple sequences with different spatial activities. S, M, and W preferentially direct bone-associated reporter expression, whereas C and D exhibit broader activity across skeletal and non-skeletal tissues. Such differences are consistent with a model in which distinct cis-regulatory sequences contribute different spatial components to developmental gene regulation (Friedman et al., 2024), whether these sequences act independently, cooperatively, or redundantly at the endogenous *Mmp13* locus remains to be established.

### 4.6. Study limitations and future directions

Several limitations should be considered when interpreting these findings. First, the embryonic experiments were performed using transient transgenic reporter constructs. Reporter expression may be influenced by integration site, transgene copy number, and the genomic environment of individual embryos. The reproducibility of the W-associated skeletal pattern across multiple independent embryos provides support for its activity but does not eliminate these limitations. Second, the embryonic reporter data were assessed qualitatively. Consequently, differences in staining intensity between constructs should not be interpreted as quantitative differences in regulatory strength.

Third, the experiments do not directly establish correspondence between the reporter expression patterns and endogenous *Mmp13* transcription in the same embryonic cells populations. Fourth, although published RUNX2 occupancy data informed candidate selection, direct binding of RUNX2 to the tested sequences in E15.5 skeletal tissues was not demonstrated. Similarly, the contribution of individual RUNX2-associated motifs to the reporter activity of the selected fragments remains to be established. Finally, endogenous deletion or sequence-specific mutagenesis experiments were not performed to determine whether W or D is required for normal *Mmp13* expression. Future studies could address these questions through targeted genomic deletion, mutagenesis of candidate transcription-factor binding motifs, analysis of endogenous *Mmp13* expression, and transcription-factor occupancy studies in defined embryonic skeletal cell populations.

## 5. Conclusions

This study demonstrates that distal cis-regulatory sequences associated with the *Mmp13* locus exhibit distinct activities in cultured cells and developing mouse embryos. Progressive fine mapping of the −20 kb regulatory region identified a 383 bp fragment, W, that retained predominantly bone-associated reporter expression across four independent transgenic embryos. In contrast, the nearby −19 kb region D directed broader expression in skeletal and non-skeletal tissues, despite significantly lower reporter activity in cultured cells. The presence of published RUNX2 occupancy and E14.5 limb histone modification signals at D further supports its interest as a candidate developmental regulatory region. Together, these findings reveal functional diversity among distal *Mmp13* regulatory sequences and highlight the importance of developmental context when evaluating cis-regulatory activity. The identification of W and characterization of D provide a foundation for future studies of the transcriptional mechanisms associated with skeletal cell differentiation and extracellular matrix remodelling.

---

**Supplementary Figure 1.**
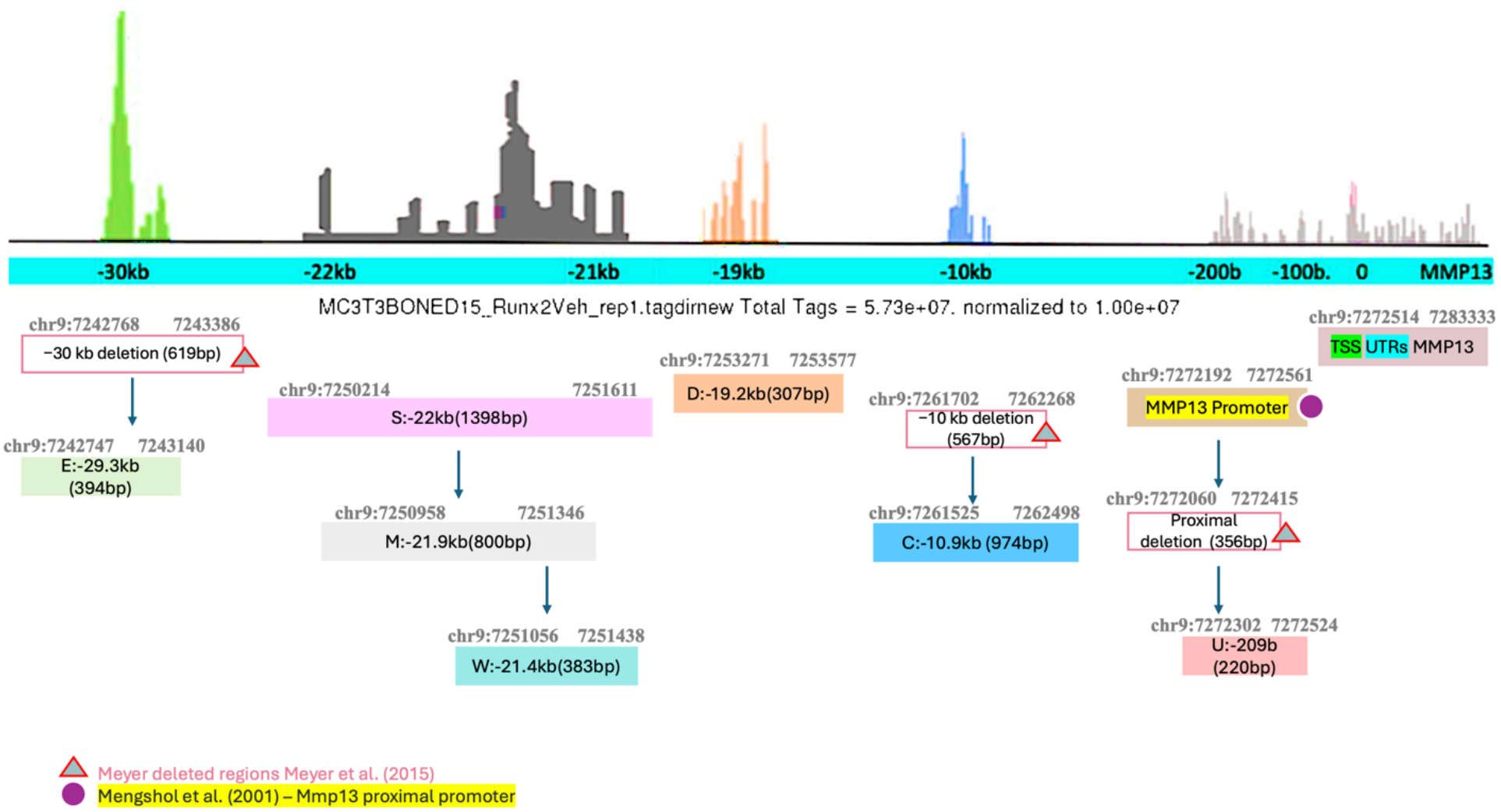
Schematic representation of the *Mmp13* regulatory landscape showing the distribution of RUNX2 binding across the genomic region upstream of the Mmp13 gene. The upper panel displays the RUNX2 ChIP-seq signal (MC3T3BONE D15_Runx2Veh_rep1), normalized to 1 × 10⁷ total tags, highlighting multiple binding peaks across the *Mmp13* locus. Previously characterized genomic deletion intervals (Meyer et al., 2015) are indicated by solid triangles (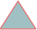). Regulatory regions are mapped relative to the *Mmp13* transcription start site (TSS), including the previously characterized proximal promoter (Mengshol et al., 2001; −322 to +47 bp; 370 bp), indicated by a solid circle (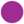). The regulatory regions examined in this study include the distal regions E (−29.77 to −29.37 kb; 394 bp), S (−22.30 to −20.90 kb; 1,398 bp), M (−21.97 to −21.17 kb; 800 bp), W (−21.46 to −21.08 kb; 383 bp), D (−19.24 to −18.94 kb; 307 bp), and C (−10.99 to −10.02 kb; 974 bp), as well as the proximal promoter region U (−209 to +10 bp; 220 bp).

**Supplementary Figure 2.**
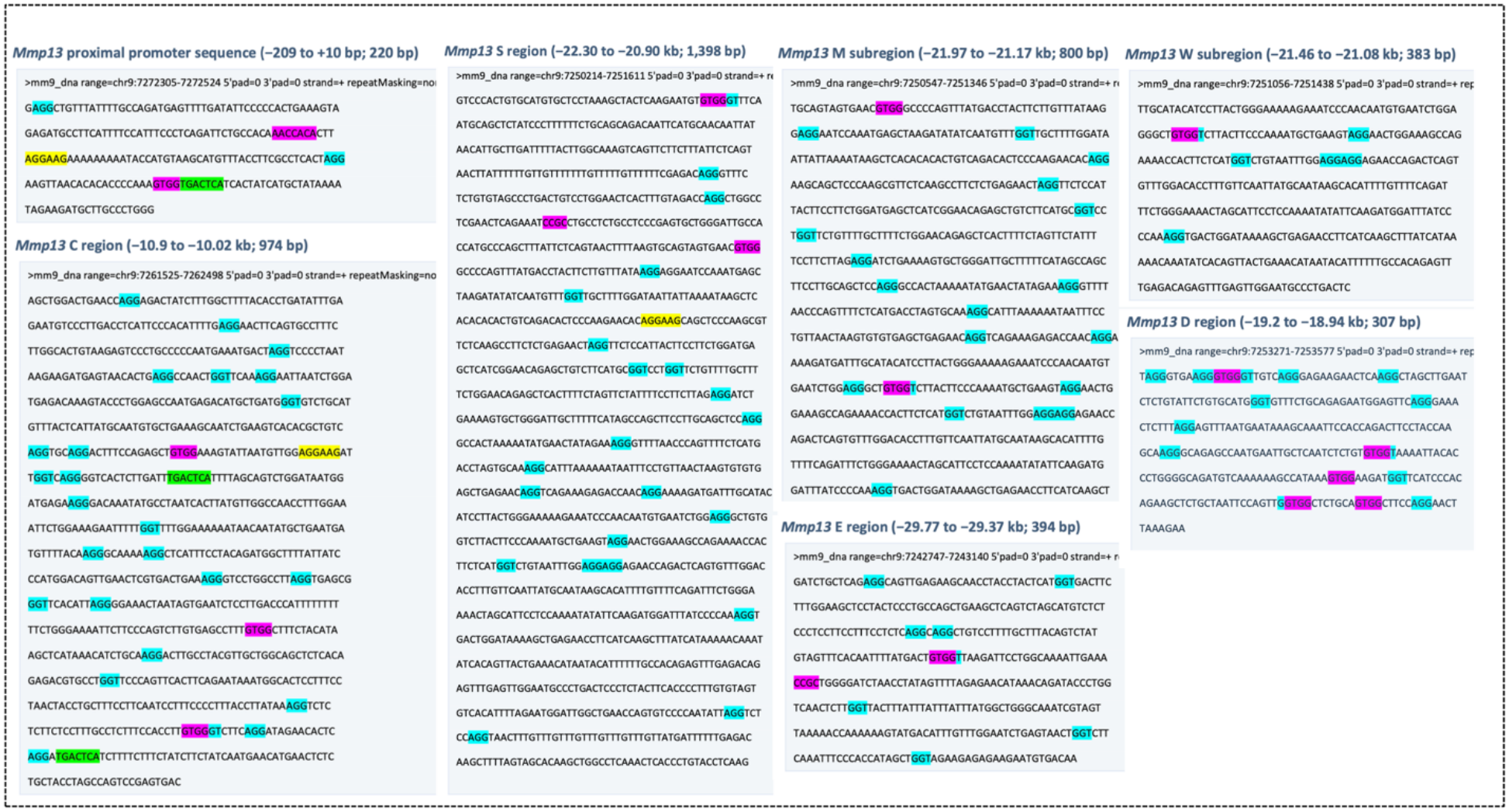
Characterization of *Mmp13* regulatory regions investigated in this study. Overview of the regulatory sequences characterized in this study, including the 220-bp proximal promoter (U promoter; −209 to +10 bp), the 974-bp C region (−10.9 to −10.02 kb), the 307-bp D region (−19.2 to −18.94 kb), the 1,398-bp S region (−22.30 to −20.90 kb), and the 394-bp E region (−29.77 to −29.37 kb). Two overlapping subregions within S, designated M (800 bp; −21.97 to −21.17 kb) and W (383 bp; −21.46 to −21.08 kb), were also characterized. All positions are given relative to the *Mmp13* transcription start site (TSS), with upstream positions indicated by negative values. Colours in the sequence alignments indicate the locations of predicted transcription factor-binding sites: RUNX2, pink; AP-1, bright green; ETS, yellow; and VDR, turquoise.

**Supplementary Figure 3.**
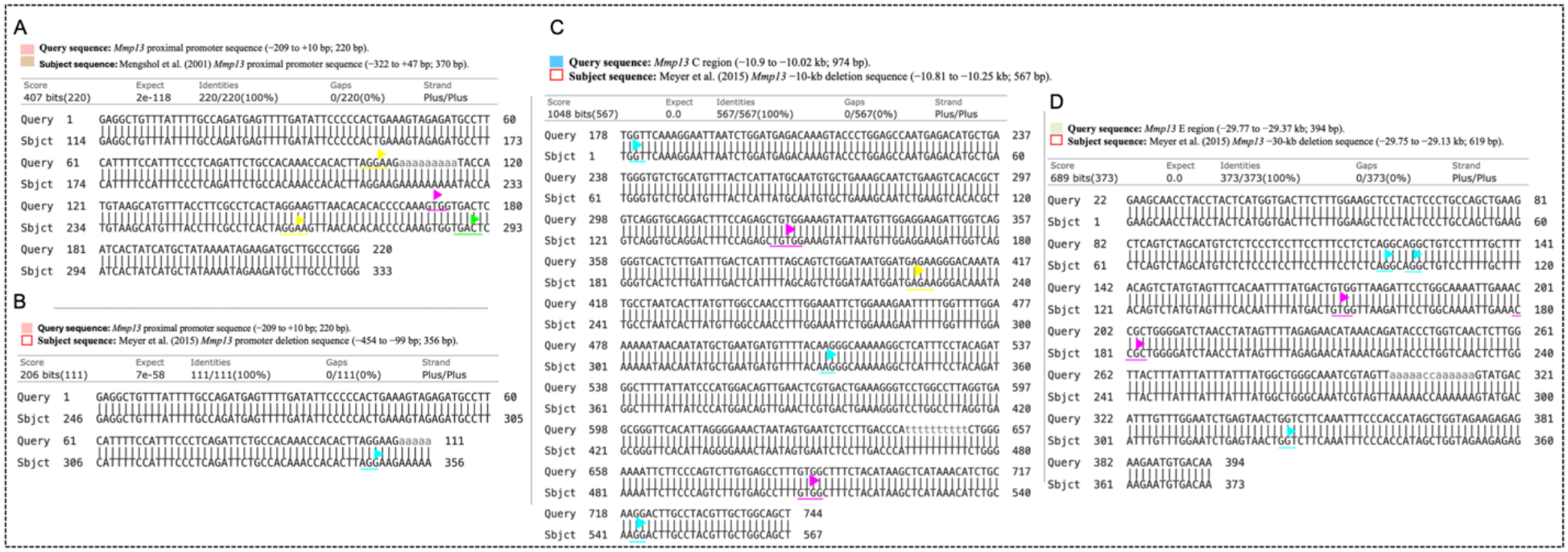
BLASTn alignments of *Mmp13* regulatory regions with previously reported sequences. (A) BLASTn alignment of the 220-bp *Mmp13* proximal promoter sequence characterized in this study (U promoter) with the corresponding proximal promoter sequence reported by Mengshol et al. (2001). (B) BLASTn alignment of the 220-bp *Mmp13* proximal promoter sequence characterized in this study (U promoter) with the corresponding 356-bp promoter sequence reported by Meyer et al. (2015). (C) BLASTn alignment of regulatory region C (974 bp) characterized in this study with the corresponding 567-bp −10-kb region reported by Meyer et al. (2015). (D) BLASTn alignment of regulatory region E (394 bp; −29-kb region) characterized in this study with the corresponding 619-bp −30-kb region reported by Meyer et al. (2015). Colours in the sequence alignments indicate the locations of predicted transcription factor-binding.

## 8. Declarations

### Ethics approval

All animal procedures were conducted in accordance with the Animals (Scientific Procedures) Act 1986 (ASPA) and under the authority of the UK Home Office project licence (PPL No. 70/9047), held by Professor George Bou-Gharios. The procedures were performed at the University of Liverpool by appropriately licensed personnel, including under Personal Licence No. I11726685. All procedures were carried out in accordance with the conditions of the relevant licences and applicable institutional requirements.

### Author contributions

Sara Ibrahim AlSalhi: Conceptualization, study design, identification and characterization of the *Mmp13* regulatory regions, cloning of selected regulatory sequences into LacZ reporter vectors, preparation of reporter constructs, experimental investigations, data acquisition, data analysis and interpretation, and manuscript preparation and writing.

Mohammad Alhashmi: Identification of the S region, generation and acquisition of S-region data, and initial subdivision of the S region, which provided the basis for subsequent cloning of additional *Mmp13* regulatory sequences. Contribution to manuscript preparation and writing.

Ke Liu: Generation of transgenic embryos and performance of embryo microinjection procedures. Contribution to manuscript preparation and writing.

George Bou-Gharios: Overall project leadership and supervision, conceptual guidance, supervision of experimental work, assessment of embryo images, interpretation of findings, and substantial contributions to manuscript writing, review, and editing.

### Data availability

The data supporting the findings of this study, including the reporter assay data, representative images of transgenic embryos, and genomic sequence analyses, are provided in the article and its supplementary materials. Additional information related to this work is available in the author’s doctoral thesis, deposited in the University of Liverpool Repository: https://livrepository.liverpool.ac.uk/3184128/.

## Acknowledgements

The authors would like to thank the University of Liverpool Biomedical Services Unit for providing animal housing and husbandry, and Dr Hazel Sutherland for their technical assistance with embryo microinjection and the generation of transgenic embryos. The authors also extend their sincere gratitude to the Saudi Ministry of Education for its generous support and funding of this research. Their support is gratefully acknowledged.

---

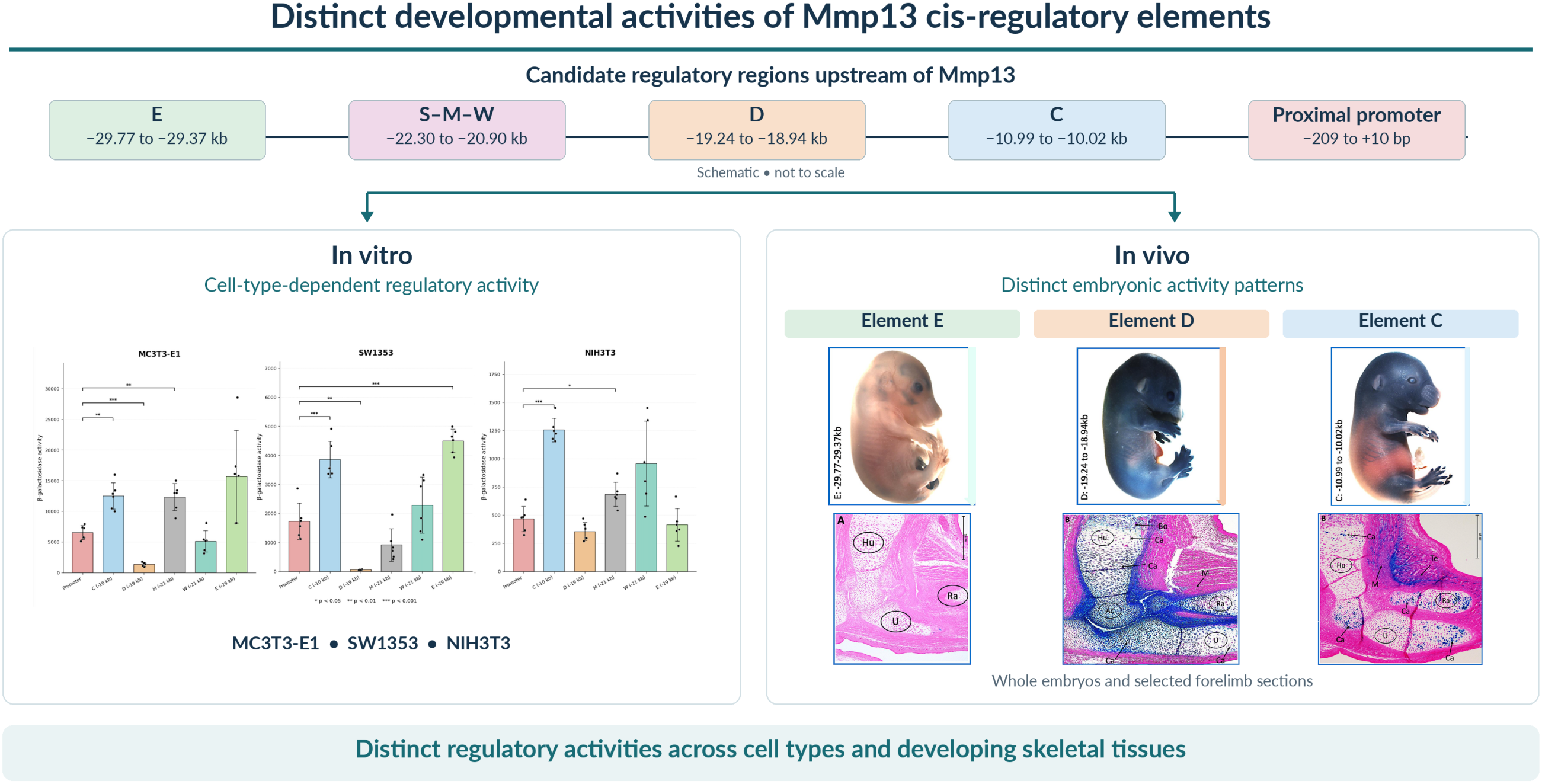

## References

1. Inada M, Wang Y, Byrne MH, et al. (2004). Critical roles for collagenase-3 (*Mmp13*) in development of growth plate cartilage and in endochondral ossification. Proceedings of the National Academy of Sciences of the United States of America, 101(49), 17192–17197. 10.1073/pnas.0407788101

2. Stickens D, Behonick DJ, Ortega N, et al. (2004). Altered endochondral bone development in matrix metalloproteinase 13-deficient mice. Development, 131(23), 5883–5895. 10.1242/dev.01461

3. Vincenti MP, Brinckerhoff CE. (2002). Transcriptional regulation of collagenase (MMP-1, MMP-13) genes in arthritis: Integration of complex signaling pathways for the recruitment of gene-specific transcription factors. Arthritis Research, 4(3), 157–164. 10.1186/ar401

4. Mengshol JA, Vincenti MP, Brinckerhoff CE. (2001). IL-1 induces collagenase-3 (MMP-13) promoter activity in stably transfected chondrocytic cells: Requirement for Runx-2 and activation by p38 MAPK and JNK pathways. Nucleic Acids Research, 29(21), 4361–4372. 10.1093/nar/29.21.4361

5. Meyer MB, Benkusky NA, Pike JW. (2014). The RUNX2 cistrome in osteoblasts: Characterization, down-regulation following differentiation, and relationship to gene expression. Journal of Biological Chemistry, 289(23), 16016–16031. 10.1074/jbc.M114.552216

6. Meyer MB, Benkusky NA, Pike JW. (2015). Selective distal enhancer control of the *Mmp13* gene identified through clustered regularly interspaced short palindromic repeat (CRISPR) genomic deletions. Journal of Biological Chemistry, 290(17), 11093–11107. 10.1074/jbc.M115.648394

7. Meyer MB, Benkusky NA, Onal M, Pike JW. (2016). Selective regulation of *Mmp13* by 1,25(OH)2D3, PTH, and Osterix through distal enhancers. Journal of Steroid Biochemistry and Molecular Biology, 164, 258–264. 10.1016/j.jsbmb.2015.09.001

8. Maston GA, Evans SK, Green MR. (2006). Transcriptional regulatory elements in the human genome. Annual Review of Genomics and Human Genetics, 7, 29–59. 10.1146/annurev.genom.7.080505.115623

9. Heintzman ND, Stuart RK, Hon G, et al. (2007). Distinct and predictive chromatin signatures of transcriptional promoters and enhancers in the human genome. Nature Genetics, 39(3), 311–318. 10.1038/ng1966

10. Creyghton MP, Cheng AW, Welstead GG, et al. (2010). Histone H3K27ac separates active from poised enhancers and predicts developmental state. Proceedings of the National Academy of Sciences of the United States of America, 107(50), 21931–21936. 10.1073/pnas.1016071107

11. Komori T. (2010). Regulation of bone development and extracellular matrix protein genes by RUNX2. Cell and Tissue Research, 339(1), 189–195. 10.1007/s00441-009-0832-8

12. Spitz F, Furlong EEM. (2012). Transcription factors: From enhancer binding to developmental control. Nature Reviews Genetics, 13(9), 613–626. 10.1038/nrg3207

13. Long HK, Prescott SL, Wysocka J. (2016). Ever-changing landscapes: Transcriptional enhancers in development and evolution. Cell, 167(5), 1170–1187. 10.1016/j.cell.2016.09.018

14. Rickels R, Shilatifard A. (2018). Enhancer logic and mechanics in development and disease. Trends in Cell Biology, 28(8), 608–630. 10.1016/j.tcb.2018.04.003

15. Friedman MJ, Wagner T, Lee H, Rosenfeld MG, Oh S. (2024). Enhancer–promoter specificity in gene transcription: Molecular mechanisms and disease associations. Experimental & Molecular Medicine, 56, 772–787. 10.1038/s12276-024-01233-y

16. Li IMH, Liu K, Neal A, et al. (2018). Differential tissue specific, temporal and spatial expression patterns of the Aggrecan gene is modulated by independent enhancer elements. Scientific Reports, 8(1), 950. 10.1038/s41598-018-19186-4

17. Frost SL, Liu K, Li IMH, et al. (2018). Multiple enhancer regions govern the transcription of *CCN2* during embryonic development. Journal of Cell Communication and Signaling, 12(1), 231–243. 10.1007/s12079-017-0440-4

